# Developmental Timing is a Target of Seasonal Adaptation of Migration

**DOI:** 10.64898/2026.12.12.773574

**Authors:** G Harrison, Delbert A. Green

**Affiliations:** Department of Ecology and Evolutionary Biology. University of Michigan—Ann Arbor. 1105 N. University Ave. Ann Arbor, MI 48109 USA

## Abstract

1. Long-distance migration imposes strong seasonal time stress, which may predict adaptation through increased development rate, but such changes may trade off with important migration traits (e.g., size). Thus, it is unclear if developmental rate is a target of adaptation in migratory contexts.
2. Here, we compare two sympatric congeneric butterflies, the migratory monarch (*Danaus plexippus*) and the nonmigratory queen (*Danaus gilippus*), to investigate how seasonal environmental cues influence developmental trajectories and adult phenotypes across divergent seasonal life history strategies. We reared both species under controlled summer-like and fall-like conditions and measured developmental timing, larval growth, adult morphology, female reproductive capacity, and mortality.
3. Monarchs completed juvenile development faster than queens under fall-like conditions, whereas developmental timing did not differ significantly between species under summer-like conditions. Monarchs attained larger larval and adult sizes than queens in both environments. Species differences in structural size emerged at earlier developmental stages in fall-like conditions. Larval development rates were consistently higher in monarchs than in queens across environments, with the disparity being greatest in the fall-like environment.
4. Monarchs maintained comparable forewing lengths, adult masses, and reproductive capacities across environments. Queens were more massive yet had a reduction in forewing length in fall-like conditions compared to summer-like conditions. Female monarchs showed greater reproductive capacity than queens across both environments.
5. We conclude that faster developmental rate in monarchs is an adaptation to time stress imposed by their seasonal migration. Monarchs escape the age-size life history tradeoff by modulating stage-specific larval growth rate.

## Introduction

Seasonal environments are characterized by temporal variation in abiotic conditions and resource availability, imposing strong constraints on the timing and coordination of organismal growth, development, and reproduction (Forrest & Miller-Rushing, 2010). This environmental heterogeneity imposes strong selection for phenotypic plasticity in growth and development (Johansson et al., 2021) and has driven evolutionary divergences in developmental schedules, phenology, and other life-history traits across insect taxa (Gotthard et al., 2026). The environmental regulation of such traits has increasingly been examined through the lens of developmental plasticity, whereby multiple phenotypes can be produced from a single genotype via developmental responses to environmental cues (Beldade et al., 2011; Johansson et al., 2021; Mateus et al., 2014). Developmental plastic responses are adaptive when an inductive cue triggers the development of a phenotype that increases fitness in a forthcoming environment (Beldade et al., 2011; Scheiner, 1993). Adaptive developmental plasticity underlies a number of seasonal insect adaptations including wing-patterning in *Bicyclus* butterflies (Dongmo et al., 2018; Mateus et al., 2014), wing dimorphism in aphids (Braendle et al., 2006; Ogawa & Miura, 2014), and diapause development across insect taxa (Denlinger, 2022).

Populations experience seasonal time constraints when a limited growing season restricts the time available for growth, development, and reproduction (Berner & Blackenhorn, 2006; Johansson et al., 2021). Developmental rate and timing are frequent targets of adaptation that allow organisms to align growth and development with the growing season. In temperate systems, shorter photoperiod signals the approaching end of the growing season (Bradshaw & Holzapfel, 2017; Gotthard, 2008; Nylin et al., 1996). In response to this time stress cue, several temperate insects have evolved plastic acceleration of juvenile development rate as a local adaptation, including *Lestes* damselflies (Johansson et al., 2021), non-migratory *Lasiommata* and *Polyommatus* butterflies (Gotthard, 2008; Nylin et al., 1989, 1995, 1996), and various cricket species (reviewed in (Masaki, 1978)). Alternatively, development can be slowed or arrested to delay maturation until favorable conditions return, allowing individuals to persist through unfavorable seasons (e.g., pre-adult stage diapause) (Lindestad et al., 2021; Nylin et al., 1989). The developmental consequences of seasonal time stress depend on the specific life history strategy employed to mitigate it (Gotthard, 2004). Most empirical examples have been shown in non-migratory species with relatively limited dispersal capacity. It remains less explored whether seasonal constraints on development drive the evolution of similar compensatory adaptations in highly dispersive migratory species that can escape deteriorating conditions before they arise.

Migration is an especially time-constrained life history strategy in which development, reproduction, and behavior must be coordinated with shifting seasonal environments across a broad geographic range (Dingle, 2014; Miller-Rushing et al., 2010). Developmental and phenological timing are therefore expected to be under strong selection, especially in long-distance migrants (Tarka et al., 2015). Rapid growth and development are predicted to be adaptive in some migratory contexts (Chaplin & Chaplin, 1981; Meiri & Yom-Tov, 2004; Roff & Fairbairn, 2007). Consistent with this prediction, migratory individuals exhibit faster growth rates than residents in some fish and insect taxa (Chaplin & Chaplin, 1981; Snyder, 1991; Wood & Foote, 1990), while migratory birds and mammals exhibit faster development rates than resident species (Meiri & Yom-Tov, 2004; Soriano-Redondo et al., 2020). Developmental timing and adult body size are linked by an age–size trade-off in numerous insect taxa, where short development periods are associated with reduced size at maturity (Degut et al., 2022; Gotthard, 2008; Kemp, 2000; Nylin et al., 1996; Rowe & Ludwig, 1991). Several non-migratory insects respond to seasonal time stress by accelerating development via body size reduction (reviewed briefly in (Johansson et al., 2021)). This creates a unique challenge for migratory insects, where selection for rapid development occurs alongside selection for large body and wing sizes, which are typically associated with migratory success (Dingle, 2014; Flockhart et al., 2017). How migratory insects reconcile these competing demands, and how selection associated with migration shapes developmental responses to seasonal environmental variation remains unclear.

The butterfly genus *Danaus* (“Tiger Milkweed” butterflies) provides a useful comparative system for investigating how long-distance migration shapes developmental adaptations to seasonal variation. Despite substantial overlap in their geographic distribution across North America, milkweed host plant usage (Brower, 1961a; Pfeiler, 2024), and nectar plant utilization (Dussourd et al., 1989) (Figure 1A), monarch butterflies (*Danaus plexippus*) and queen butterflies (*Danuas gilippus*) exhibit contrasting life-history strategies with respect to migration. Monarchs are iconic for their annual North American migration where butterflies emerge in fall in reproductive diapause and fly up to 4,000 km to overwintering sites in central Mexico. Overwintering individuals begin northward remigration in early spring and seed 2-4 overlapping breeding generations that progressively recolonize the northern breeding range throughout spring and summer (Brower, 1995; Flockhart et al., 2013). In contrast, queens have a more restricted northern breeding range compared to monarchs (Pfeiler, 2024) (Figure 1A). Queens are suspected of undergoing short seasonal displacements but show little evidence of consistent long-distance migratory behavior (Einem, 2003; Hobson et al., 2021). Thus, while both species potentially show seasonal behavioral changes, the relative magnitudes of their displacements (long distance migration from high latitudes for monarchs versus broad-scale retreats from mid-latitudes for queens) predicts different relative levels of seasonal time stress and associated adaptive responses.

**Figure 1.**
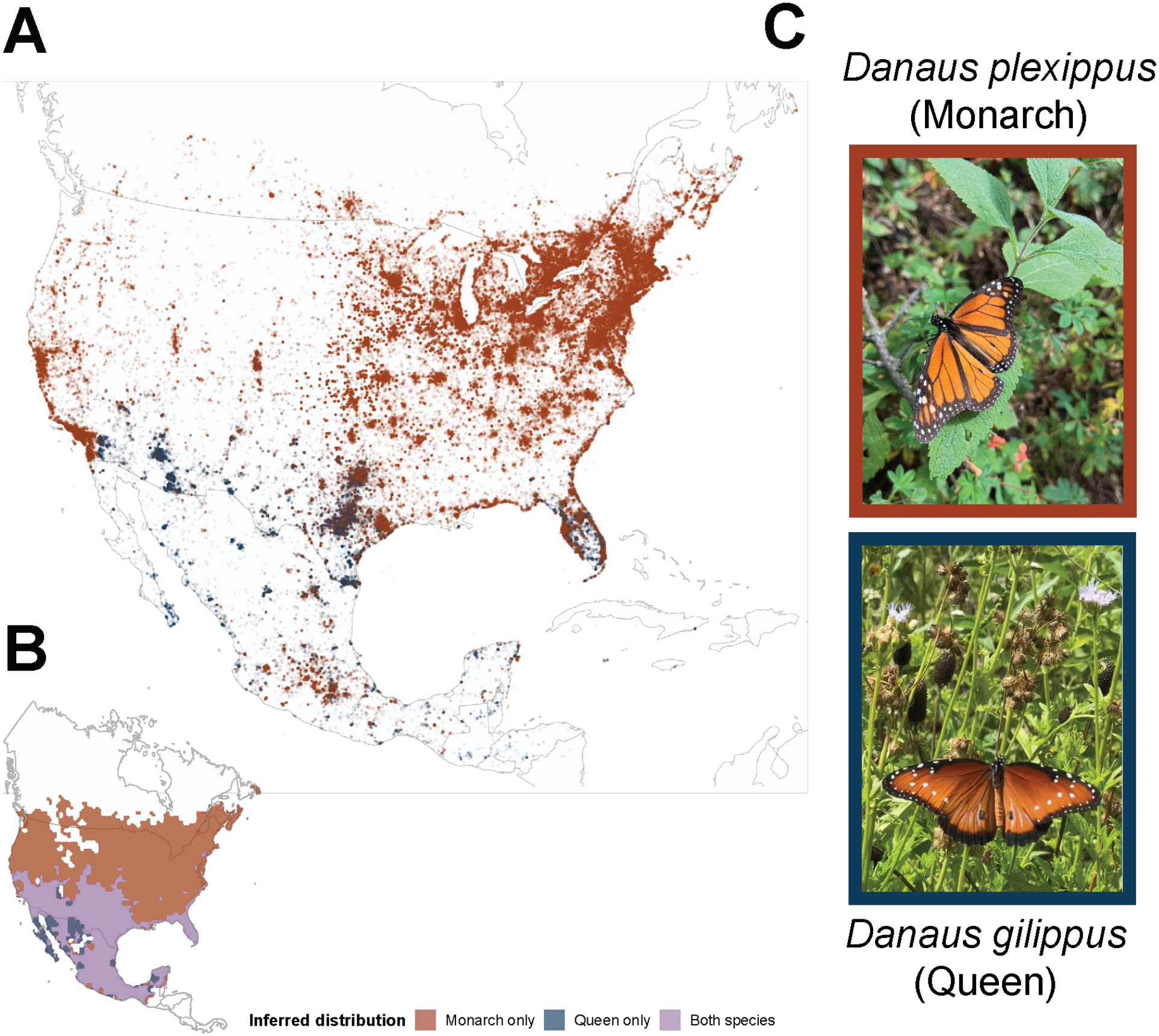
(A) Occurrence records for monarch (*Danaus plexippus*) and queen (*Danaus gilippus*) butterflies in Canada, the United States, and Mexico compiled from iNaturalist and GBIF. iNat observations were restricted to ‘research-grade’ only. (B) Generalized geographic ranges for each species constructed using all occurrence records plotted onto a shared 50-km grid in a Lambert azimuthal equal-area projection. Regions are colored by species occurrence or co-occurrence. (C) Adult monarch butterfly at the El Rosario overwintering cluster, Michoacán, Mexico (upper panel). Adult queen butterfly nectaring on palmleaf mistflower (*Conoclinium dissectum*) at Ladybirdy Johnson Wildflower Center in Austin, TX (lower panel).

Monarchs show developmental timing plasticity to different environmental cues, including temperature, photoperiod, and host plant characteristics (Freedman et al., 2017; Goehring & Oberhauser, 2002; Zalucki, 1982). However, it is not clear which, if any, of these responses are adaptations to migration. Monarch development rate is positively correlated with temperature up to an optimal threshold, beyond which extreme temperatures become detrimental (Solensky & Larkin, 2003; York & Oberhauser, 2002). Photoperiodic cues influence monarch developmental timing in different directions and magnitudes depending on the specific population and environmental context (Freedman et al., 2017; Goehring & Oberhauser, 2002). In contrast, work examining developmental responses to environmental cues across closely related *Danaus* species, including *D. gilippus*, is limited (but see (Zalucki & Kitching, 1982) and (Singh et al., 2017) for work on *Danaus chrysippus*). Here we examined plasticity in development and growth across different environmental conditions (summer- and fall-like conditions) in monarch and queen butterflies in a common garden setting. We tested species under simultaneous temperature and photoperiod differences to approximate seasonal environmental change.

## Materials and Methods

### Butterfly collection and husbandry

Wild caught queen butterflies used for rearing were caught in Austin, TX at Lady Bird Johnson Wildflower Center in late May, 2025. Wild caught monarch butterflies used for rearing were caught in the greater southeast MI area between mid-July and early-August, 2025. Individuals were kept in mesh cages in an environmental chamber with summer-like conditions (14L:10D, 28 ℃:21 ℃) and were allowed to nectar *ad libitum* from lab grown tropical milkweed plants (*Asclepias curassavica*) as well as artificial butterfly nectar (Birds Choice NP1005) (83.5 g nectar powder/ 850 mL of water). Mated pairs were separated into egg-laying cages where they were provided milkweed plants for egg collection.

Neonate caterpillars were removed upon hatching and rearing was conducted in split-brood fashion where caterpillars from each family line were evenly and randomly assigned to either summer- or fall-like rearing conditions. Caterpillars were reared at low density (< 14 individuals per cage) in small mesh laundry bags where they were provided with fresh *A. curassavica* plants daily. Caterpillars were reared in either a summer- or fall-like environmental chamber. Summer-like rearing conditions (14L:10D, 28 ℃:21 ℃) were chosen to approximate warm, long-day summer conditions in southern Michigan (hereafter, “summer conditions”). Fall treatment cages were reared in a separate environmental chamber with Fall-like conditions (10L:14D, 25 ℃:18 ℃) chosen to reflect the shortened photoperiod and cooler temperatures experienced by monarchs during the autumnal season in the northern breeding range (hereafter, “fall conditions”).

### Adult Morphological Analysis

Upon eclosion, adult butterflies were allowed six hours to complete meconium shedding, wing expansion and sclerotization processes. Adults were tested for the protozoan parasite *Ophryocystis elektroscirrha* (OE). Infected butterflies were frozen and excluded from downstream analyses. Uninfected butterflies were separated into mesh cages by sex within their respective rearing chambers. Adults were allowed to feed on artificial butterfly nectar *ad libitum* for ten days post-eclosion. On day ten post-eclosion, adult butterflies were flash frozen in liquid nitrogen at a standardized timepoint (14:00 +/- 1:00 hr) and specimens were stored at −80 ℃.

Individuals were massed at eclosion using an OHAUS Pioneer analytical balance to the nearest milligram. Adult butterflies were imaged using a standardized flattening setup to ensure consistent wing presentation. Forewing length was measured in Fiji v. 1.54p (Schindelin et al., 2012). Adult forewing length (mm) and mass (g) were analyzed using linear mixed-effects models with a Gaussian error distribution. Adult mass was log-transformed to meet assumptions of normality. Fixed effects included species, environment, sex, and the species × environment interaction. Random intercepts accounted for family line and larval cage identity.

### Reproductive Analysis

Females were dissected for mature oocyte counts to assess reproductive development at day ten post-eclosion. Mature oocytes were classified as those enveloped by a fully developed, ridged chorion. Mature oocyte counts were analyzed using a zero-inflated negative binomial generalized linear mixed model (GLMM) to account for overdispersion and females with zero oocytes. Fixed effects included species, environment, and their interaction, with random intercepts for family line and larval cage. Model selection for zero-inflation was performed using AIC comparison between different ZI component formulations, with an intercept-only model having the best fit.

### Larval Morphological and Developmental Analysis

Larval measurements were conducted on day eight post-hatch as the majority of monarch larval mortality occurs before this point (Zalucki et al., 2001; Zalucki & Malcolm, 1999) and larval mass at day eight is related to larval development rate (Freedman et al., 2020). Caterpillars were imaged then massed using an OHAUS Pioneer analytical balance to the nearest milligram. Head capsule diameter was measured in Fiji. Larval instars were assigned using head capsule diameter via a custom pipeline implemented in R v4.5.1 (R Core Development Team 2025) using the package ‘targets’ v1.12.0 (Landau, 2021). Instar classification was performed separately for each species × environment combination. For each subset, Gaussian finite mixture models were fitted using the package ‘mclust’ v6.1.2 (Scrucca et al. 2023) specifying two components (G = 2) to represent adjacent instars within each environmental treatment (instars 3– 4 in Fall and instars 4–5 in Summer). Individual larvae were then assigned to an instar based on their standardized distance (z-score) from each cluster mean. Specifically, individuals within ±2 standard deviations of a cluster mean were assigned to the corresponding instar.

To reduce misclassification, an “ambiguous” category was defined for individuals with head capsule measurements outside ±2 standard deviations of either cluster mean (i.e., beyond the combined upper and lower bounds of both distributions as well as between cluster distributions). Any individual flagged as ambiguous was excluded from downstream analyses including instar (n = 7 summer monarchs; 7 fall monarchs; 3 summer queens; and 2 fall queens). Individual cluster means were compared to published head capsule diameter values for monarch instars to validate instar classifications (Kuda, 2008). To independently assess instar assignments, a random subset of 62 monarch caterpillar images (approximately 20% of the sample) was visually classified according to the morphological criteria described by (Neupane et al., 2024). Manual classifications aligned with our head-capsule-based assignments for 58 of 62 individuals assessed (93.5%), supporting the accuracy of our cluster-based approach.

Head capsule scaling and larval mass were analyzed separately within each environment to avoid confounding caused by non-overlapping instars across environments. For both environments, head capsule diameter was log-transformed and analyzed with linear mixed models (LMMs) (Gaussian) with species and instar as fixed effects including their interaction. Random intercepts were included for cage and family. Brooks–Dyar ratios for the relevant molt step (Fall: instar 3→4; Summer: instar 4→5) were obtained by exponentiating the estimated difference in mean log head capsule diameter between consecutive instars. 95% confidence intervals were calculated by exponentiating the corresponding confidence limits. Species differences in Dyar scaling within each environment were tested by comparing the consecutive instar increments between species. Fall larval mass was analyzed using the same model structure. Summer larval mass was analyzed using a Gamma GLMM with a log-link function as all other model permutations failed one or more model-fit diagnostics. Environmental plasticity across fourth instar phenotypes (head capsule diameter and mass) were log-transformed and analyzed with LMMs (Gaussian). Fixed effects included species, environment, and their interaction, with random intercepts for family and cage.

Development time (larval, pupal, and total duration) was analyzed with LMMs (Gaussian) where fixed effects included species, environment, and their interaction. Random intercepts for family and cage were included. To evaluate larval developmental progression at a common age, the proportion of individuals in each larval instar at day eight post-hatch was calculated for each species and environment. Chi-squared tests were used to assess differences in instar distributions, and Cramér’s V was used to quantify effect sizes.

Growing degree days (GDD) were calculated using the lower developmental threshold for monarchs of 11.5°C (Yang et al., 2022; Zalucki & Kitching, 1982). Daily GDD were calculated as the time-weighted sum of temperatures above the developmental threshold during the light and dark periods *(GDD per day = (T_day_ − 11.5) × light hours/24 + (T_night_ − 11.5) × dark hours/24)* and summed across each individual’s developmental period. Species-specific lower developmental thresholds are poorly characterized among North American butterflies (Cayton et al., 2015); thus the 11.5°C threshold was applied to both species as a common reference in the absence of a queen-specific threshold. Total accumulated GDD was analyzed with a LMM (Gaussian). Fixed effects included species, environment, and their interaction, with family line and cage included as random effects.

### Cumulative mortality

Cumulative mortality was calculated for each caterpillar cage as the proportion of initial neonates that did not survive to eclosion. Cumulative mortality was analyzed using a beta-binomial generalized linear mixed-effects model with a logit link. The response was specified as the number of deaths and survivors per cage, with species, environment, and their interaction included as fixed effects and family included as a random intercept. Adult mortality post-eclosion was negligible across all groups and was excluded from inferential analyses.

### Data analysis and statistics

Data were analyzed in R v4.5.1 using LMMs and GLMMs implemented in ‘lme4’ v1.1.37 (Bates et al., 2015) and ‘glmmTMB’ v1.1.11 (McGillycuddy et al., 2025). Model fitting and residual diagnostics were assessed using ‘DHARMa’ v0.4.7 (Hartig 2024), and candidate models were compared using AIC scores. Summary statistics for each model were generated using Type III ANOVA via the ‘car’ package v3.1.3 (Fox & Weisberg, 2019). Estimated marginal means (EMMs) were calculated using ‘emmeans’ v1.11.2 (Lenth & Piaskowski, 2026) to obtain predicted values ± SE, which were back-transformed to the original scale where appropriate. Statistical significance of fixed effects was assessed using Type III Wald χ² tests.

### Occurrence-based distribution mapping

Occurrence records for *Danaus gilippus* were retrieved from iNaturalist using a query including the terms: “*Danaus gilippus*”, “*Danaus gilippus berenice*”, and *“Danaus gilippus thersippus*”. Only research-grade quality records were retained and records outside of Canada, Mexico, and the continental United States were excluded. Occurrence records for *Danaus plexippus* were obtained from the Global Biodiversity Information Facility (GBIF) which employs the GBIF Backbone Taxonomy dataset (GBIF.org, 2026). Monarch records were processed to retain only those listed taxonomically as “*Danaus* (*Danaus*) *plexippus* (Linnaeus, 1758)” or “*Danaus plexippus plexippus* (Linnaeus, 1758)”. Twenty records identified during data inspection as extreme northerly outliers were excluded before constructing the generalized distribution.

We constructed generalized geographic ranges for monarch and queen butterflies using compiled occurrence records. Records were assigned to a shared 50-km grid in a Lambert azimuthal equal-area projection centered at 45° N, 100° W. For each species, we identified occupied grid cells and excluded cells that had no neighboring occupied cells. We then generalized the remaining occupied-cell geometries using a 50-km outward buffer followed by a 50-km inward buffer to smooth boundaries and bridge small gaps in the distributions. We calculated the intersection of the two generalized ranges to represent their inferred geographic overlap. Our generalized ranges are derived from occurrence records recorded at varying times of year across numerous years; thus, they do not reflect seasonal variability in either species’ range.

## Results

### Developmental timing

Across both species, larval and pupal durations were both significantly shorter under summer conditions relative to fall conditions (all within-species seasonal pairwise comparisons: p < 0.0001 for both developmental stages). Differences in juvenile development times between species were environment dependent, however. Significant species × environment interactions were detected for total development time (χ² (1) = 20.09, p < 0.001), larval development time (χ² (1) = 6.81, p = 0.009) and pupal development time (χ² (1) = 12.80, p < 0.001). In summer conditions, total development time did not differ significantly between species (21.5 ± 0.36 days for monarchs vs. 21.6 ± 0.55 for queens, p = 0.877). In contrast, under fall conditions monarchs exhibited significantly shorter total development times than queens (31.7 ± 0.36 days for monarchs vs. 33.4 ± 0.55 for queens, p = 0.010; Figure 2C). In summer conditions, larval duration did not differ significantly between species (12.3 ± 0.34 days for monarchs vs. 12.5 ± 0.53 for queens, p = 0.763; Figure 2A), nor did pupal duration (9.19 ± 0.10 days for monarchs vs. 9.08 ± 0.10 for queens, p = 0.424; Figure 2B). Under fall conditions, however, larval development time trended towards being shorter in monarchs than in queens, but this difference was not statistically significant (17.8 ± 0.34 days for monarchs vs. 19.0 ± 0.53 for queens, p = 0.0747; Figure 2A). Fall pupal development time was significantly shorter in monarchs than in queens (13.9 ± 0.10 days for monarchs vs. 14.48 ± 0.10 for queens, p < 0.001; Figure 2B). Cumulative mortality did not differ significantly between species (χ² = 0.47, p = 0.495) or environmental treatments (χ² = 1.30, p = 0.255), and the species × environment interaction was not significant (χ² = 0.05, p = 0.815; Table 2).

**Figure 2.**
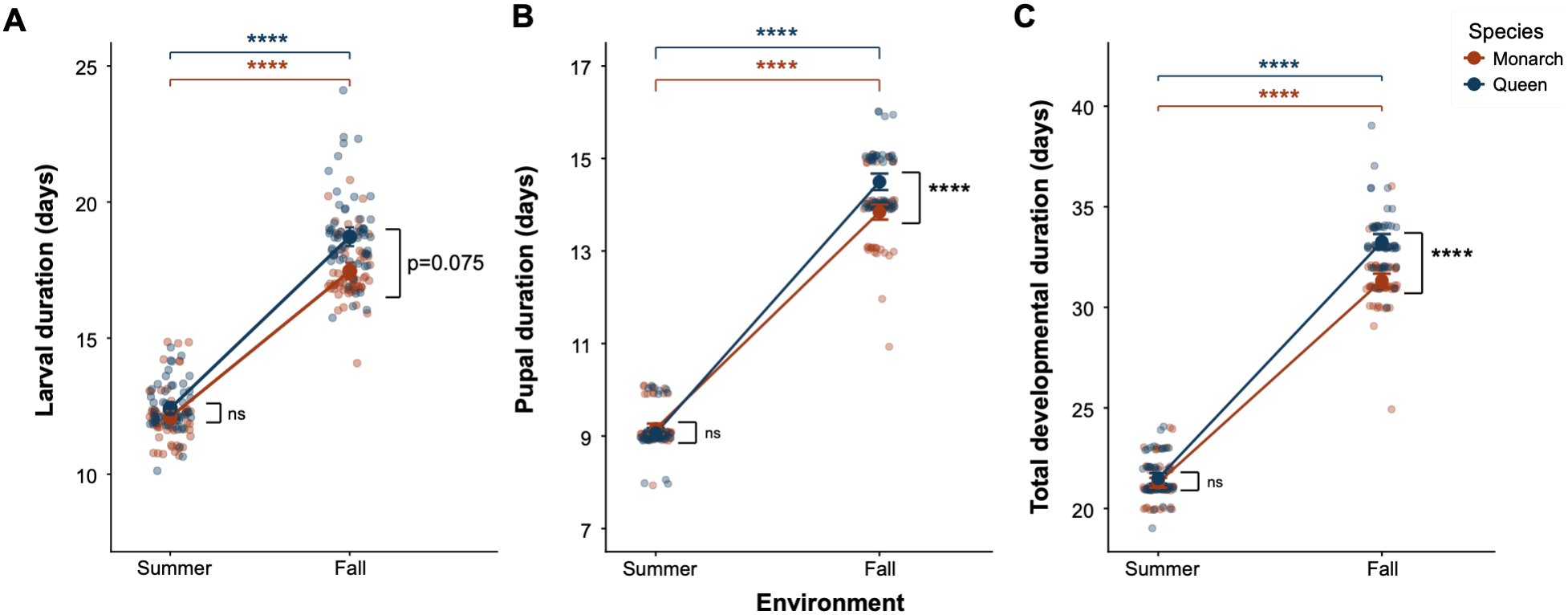
Development time separated by life stage: (A) larval duration (B) pupal duration, and (C) total pre-adult duration. Error bars represent the lower and upper bounds of the model-based 95% confidence intervals.

Both species accumulated significantly more GDD under fall conditions than under summer conditions, with queens accumulating 315 ± 7.68 vs. 293 ± 7.69 GDD (p < 0.001) and monarchs accumulating 299 ± 4.82 vs. 291 ± 4.84 GDD (p = 0.0095). A significant species × environment interaction was detected for accumulated GDD (F = 10.64, p = 0.003; Table 1) owing to a greater increase in fall conditions in queens than in monarchs (7.4% GDD increase in queens, p < 0.001; 2.8% increase in monarchs, p = 0.0095). Within each environment, accumulated GDD did not differ significantly between species (fall: p = 0.141; summer: p = 0.840).

**Table 1.** Calculated degree-day accumulation (GDD) for monarch and queen butterflies reared under summer- and fall-like environmental conditions. Values represent arithmetic means and standard errors for calculated GDD. Fixed effects were evaluated using Type III ANOVA with Satterthwaite-approximated degrees of freedom from a log-transformed linear mixed-effects model. Significant effects are bolded.

| **Growing Degree Days (GDD)** |  |  |  |
| **Species** | **Environment** | **Mean GDD** | **Standard Error (SE)** |
|---|---|---|---|
| Queen | Fall | 313.5 | 1.84 |
|  | Summer | 292.3 | 1.83 |
| Monarch | Fall | 295.2 | 1.63 |
|  | Summer | 289.3 | 1.72 |
| **Fixed Effects** |  |  |  |
| **Effect** | **F** | **df** | **P** |
| Species | 0.97 | 1, 5.11 | 0.370 |
| **Environment** | **51.68** | **1, 51.68** | **<0.001** |
| **Species x Environment** | **10.64** | **1, 30.05** | **0.003** |

Assessing larval phenotypes at a common time (8 days) allowed us to measure instar-specific larval developmental rates in both species and environments. Instar distributions differed significantly between species within both environments. In summer conditions, larvae of both species reached instars 4 or 5. Monarchs showed a significantly higher proportion of instar 5 larvae compared to queens (92% vs 64%; χ² = 17.33, p < 0.001, Cramér’s V = 0.36; Figure 3A). In fall conditions, larvae of both species reached instars 3 or 4. Monarchs showed a significantly higher proportion of larvae in instar 4 compared to queens (78% vs. 34%; χ² = 28.17, p < 0.001, Cramér’s V = 0.44; Figure 3A).

**Figure 3.**
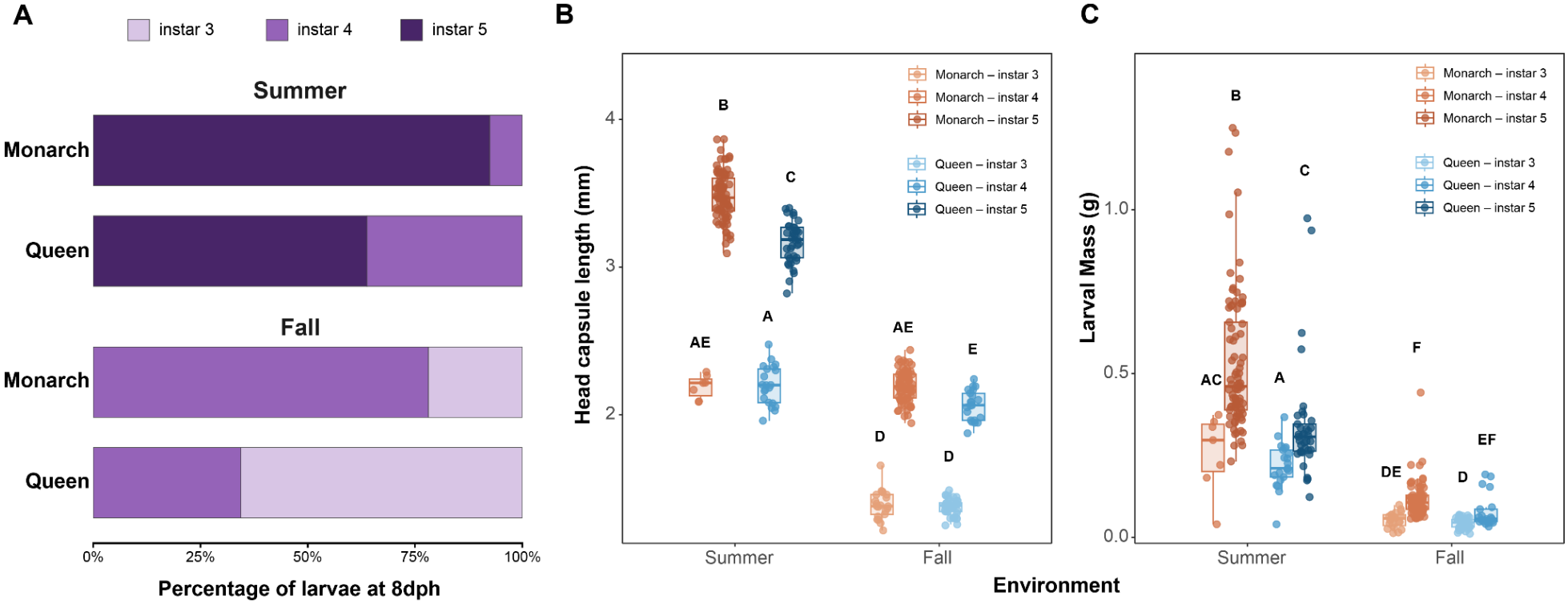
Larval phenotypes on day eight post hatching: (A) instar proportions, (B) head capsule diameter, and (C) larval mass. Letters above groups indicate significant differences between groups. Boxes denote inter-quartile range (IQR) while whiskers extend to 1.5* IQR.

### Instar-specific larval growth

Because different larval instar transitions occurred in the different environments, structural growth (as measured by larval head capsule diameter) can only be compared between species within each environment. Dyar ratios for instar 4 to 5 transitions (summer conditions) were 1.584 (1.520–1.652) for monarchs and 1.440 (1.400–1.480) for queens. There was a greater increase in structural size from instar 4 to instar 5 in monarchs than in queens (χ² (1) = 17.65, p < 0.0001). Head capsule diameter was not significantly different between species at instar 4 (p = 0.8816; Figure 3B). Monarchs reached significantly greater structural sizes at instar 5 compared to queens (3.48 ± 0.02 mm for monarchs vs. 3.17 ± 0.03 mm; p < 0.0001; Figure 3B).

For structural growth at the transition of instar 3 to 4 (fall conditions), Dyar ratios were 1.565 (95% CI: 1.522–1.610) for monarchs and 1.512 (95% CI: 1.473–1.552) for queens. The species × instar interaction was marginal but did not reach statistical significance (χ² (1) = 3.83, p = 0.05049), and there was no significant species effect (χ² (1) = 0.85, p = 0.356). Head capsule diameter was not significantly different between species at instar 3 (p = 0.3575; Figure 3B) but was significantly different at instar 4 (2.18 ± 0.02 mm for monarchs vs. 2.07 ± 0.03 mm; p = 0.0012; Figure 3B).

Larval mass showed broadly similar patterns to head capsule diameter. In summer conditions, species differences in larval mass were not significant at instar 4 (p = 0.4632; Figure 3C) but were significant at instar 5 (0.518 ± 0.038 grams for monarchs vs. 0.318 ± 0.03 grams for queens; p < 0.0001; Figure 3C). The species × instar interaction was marginal (χ² = 3.07, p = 0.0798), and there was no significant species effect (χ² (1) = 0.54, p = 0.463). In fall conditions, species differences in larval mass were not significant at instar 3 (p = 0.222; Figure 3C) but were significant at instar 4 (0.1003 ± 0.01 grams for monarchs vs. 0.0691 ± 0.01 grams for queens; p = 0.0195; Figure 3C).

Both species contained instar 4 larvae in both environments, allowing us to directly compare environmental plasticity of structural growth and mass at a common developmental stage. Instar 4 structural size was significantly reduced in fall conditions compared to summer conditions in queens (2.06 ± 0.05 vs. 2.21 ± 0.05, p = 0.0007; Figure 4A), but there were no significant differences between fall and summer in monarchs (2.19 ± 0.03 vs. 2.18 ± 0.06, p = 0.9168; Figure 4A), driving a significant species × environment interaction (χ² = 4.11, p = 0.043). Instar 4 larval mass did not differ significantly by environment (χ² = 0.36, p = 0.546), or by species (χ² = 1.09, p = 0.297), and the species × environment interaction was marginal (χ² = 3.43, p = 0.064). Summer-reared individuals had greater mass than fall-reared individuals in both monarchs (0.237 ± 0.046 g vs. 0.107 ± 0.011 g, p = 0.0003; Figure 4B) and queens (0.219 ± 0.029 g vs. 0.081 ± 0.011 g, p < 0.0001; Figure 4B).

**Figure 4.**
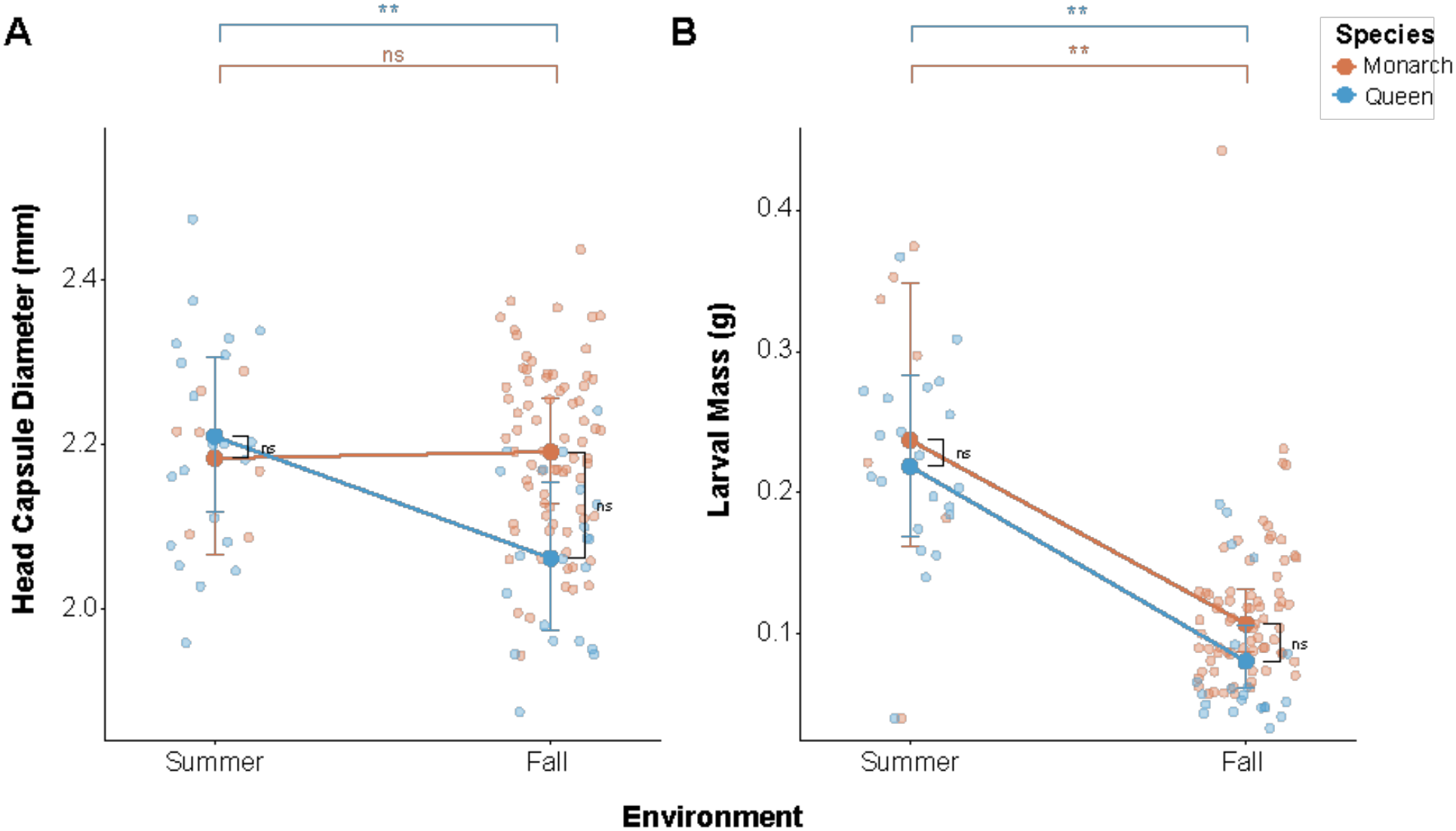
Instar four larval phenotypes in summer- and fall-like environments: (A) head capsule diameter, (B) larval mass. Error bars represent 95% confidence intervals.

### Adult Phenotypes

We assessed adult mass and forewing length in all individuals and reproductive development in females. Queens showed significant environmental plasticity in adult mass (0.383 ± 0.02 g in fall vs. 0.353 ± 0.02 g in summer, p = 0.015; Figure 5A), but monarchs did not (0.552 ± 0.02 in fall vs. 0.568 ± 0.02 g in summer, p = 0.386; Figure 5A), driving a significant species × environment interaction (χ² = 5.92, p = 0.015). Across species, males were heavier than females (χ² = 36.45, p < 0.001). Monarchs were heavier than queens in both fall (p = 0.0012; Figure 5A) and summer conditions (p = 0.0003; Figure 5A).

**Figure 5.**
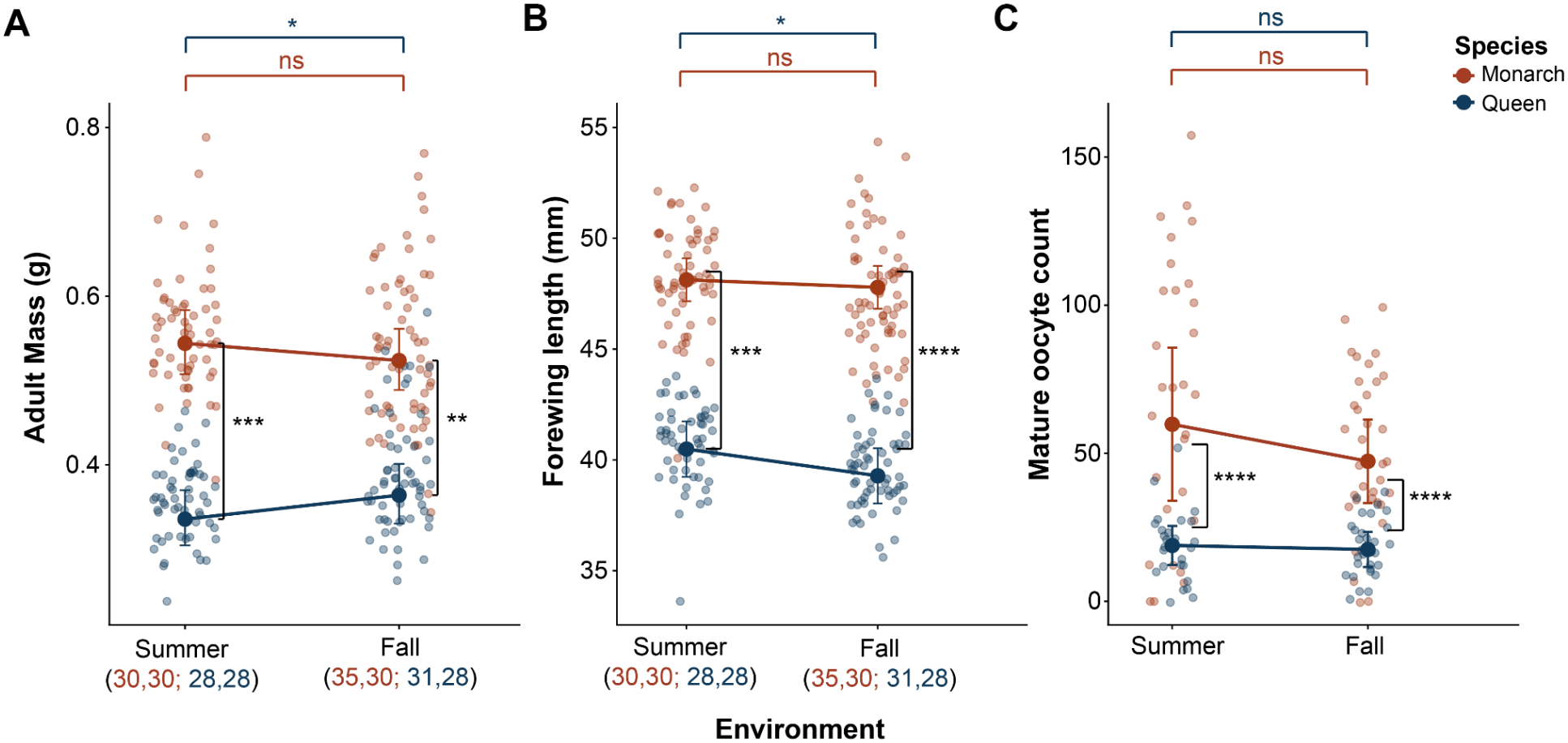
Adult phenotypes: (A) mass at eclosion, (B) forewing length, and (C) mature oocyte count ten days post-eclosion. Error bars represent the lower and upper bounds of the model-based 95% confidence intervals. For adult mass and forewing length, numbers of phenotyped individuals by sex (females, males) are indicated in parentheses.

Forewing length was primarily influenced by species and environment. Monarchs had longer forewings than queens in both fall (47.9 ± 0.47 mm vs. 39.5 ± 0.56 mm; p < 0.0001; Figure 5B) and summer conditions (48.6 ± 0.48 mm vs. 40.7 ± 0.57 mm; p < 0.0001; Figure 5B). Queen forewing length was significantly greater in summer-reared than fall-reared individuals (p = 0.036; Figure 5B). Monarchs did not show significant plasticity in forewing length across environments (p = 0.246; Figure 5B). Sex had a marginal but nonsignificant effect such that males were larger than females on average across both species (χ² = 3.53, p = 0.060).

Mature oocyte production in adult females was species-specific but was not significantly influenced by environment. Monarchs produced significantly more mature oocytes than queens in both fall (49.3 ± 7.4 vs. 18.3 ± 3.1; p < 0.001; Figure 5C) and summer conditions (62.3 ± 13.7 vs. 19.7 ± 3.5; p < 0.001; Figure 5C). Environment did not significantly affect mature oocyte number within either species (Queens: p = 0.636; Monarchs: p = 0.194).

## Discussion

### Adaptive plasticity in development time

Our data support the hypothesis that eastern North American monarchs show adaptive plasticity in development time in response to fall-like environmental cues. While monarchs and queens showed comparable developmental durations under summer conditions (larval, pupal, and total development times), monarchs completed both pupal and total pre-adult development significantly more quickly than queens in fall conditions (Figure 2). Both species increased overall development time in fall conditions compared to summer conditions, but monarchs did so to a lesser extent. This environmental difference is likely due to slower development in cooler temperatures, which has been observed previously in monarchs (Solensky & Larkin, 2003; York & Oberhauser, 2002; Zalucki & Kitching, 1982). Slower development in queens is likely not a stress response because queens did not show a significant increase in mortality in fall conditions when compared to monarchs or summer-reared queens (Table 2), nor did they show reduced adult mass (Figure 5A) or reproductive capacity (as measured by MO counts; Figure 5C).

**Table 2.** Observed cumulative mortality of monarch (*Danaus plexippus*) and queen (*Danaus gilippus*) butterflies reared under summer- and fall-like environmental conditions. Values represent arithmetic means and standard errors for observed mortality events that occurred between neonate hatching and adult eclosion. Fixed effects were evaluated using Type III Wald chi-square tests from a beta-binomial generalized linear mixed-effects model.

| **Observed Mortality** |  |  |  |
| **Species** | **Environment** | **Observed mortality (%)** |  |
|---|---|---|---|
| Queen | Fall | 27.16 |  |
|  | Summer | 20.83 |  |
| Monarch | Fall | 20.43 |  |
|  | Summer | 10.42 |  |
| **Fixed Effects** |  |  |  |
| **Effect** | **χ<sup>2</sup>** | **df** | **P** |
| Species | 0.47 | 1 | 0.495 |
| Environment | 1.30 | 1 | 0.255 |
| Species x Environment | 0.05 | 1 | 0.815 |

Monarchs’ shift in developmental timing only under fall conditions is consistent with adaptive developmental plasticity shaped by the seasonal pressures of their annual migration. Two major drivers of timely development in monarchs are freeze-avoidance and migration success. Monarchs are obligate migrants since they are freeze susceptible and cannot survive winters in their northern breeding range (Larsen & Lee, 1994). As well, autumnal monarchs must complete development in time to begin migrating within an optimal sun angle-at-solar-noon window (SASN) or suffer substantial migratory fitness cost (Taylor et al., 2019). In contrast to autumn migrants, neither queens nor summer-breeding monarchs face similar seasonal constraints on development, which is consistent with the convergence of their developmental durations under summer conditions. Our results potentially resolve an apparent discrepancy in environmentally plastic developmental timing measured in previous work. Goehring and Oberhauser (2002) showed that shorter and decreasing photoperiods reduce development times in North American migratory monarchs, whereas Freedman et al. (2018) showed that similar conditions increase development times in resident monarch populations from Australia. These different results are expected if long-distance migration, specifically, drives adaptive developmental timing in monarchs versus this being a more general feature of the species.

Chaplin and Chaplin (1981) similarly found migration-related adaptive developmental plasticity when comparing the migratory giant milkweed bug *Oncopeltus fasciatus* and the resident milkweed bug *Lygaeus kalmii*. *O. fasciatus* showed higher net nymphal growth rates under autumn-like conditions, but not under summer-like conditions. Feeding behavior, respiratory metabolism, and assimilation efficiency were more consistent across seasonal environments in *O. fasciatus* than in the *L. kalmii*, which experienced marked decreases in these traits under cooler, autumn-like conditions. Our GDD results are consistent with this pattern in that monarchs maintain more consistent thermal requirements for development across seasonal environments than do resident queens.

### Life history (age-size) tradeoff

We find that the relationship between age and size at eclosion differs between monarchs and queens in North America. The age-size tradeoff, which holds that reduced development time leads to smaller (reduced mass) adults, has been repeatedly documented in various insects (Degut et al., 2022; Gotthard, 2008; Kemp, 2000; Nylin et al., 1996; Rowe & Ludwig, 1991). Queens conformed to this pattern, as summer conditions reduced development time and adult size compared to fall conditions (Figure 5A). In contrast, monarchs did not show an age-size tradeoff, as summer conditions reduced development time but did not significantly change adult mass (Figure 5A). This pattern may reflect a constraint imposed by long-distance migration on the age–size relationship. Large body and forewing sizes are associated with migratory performance in migratory monarch populations (Altizer & Davis, 2010; Freedman et al., 2020). This sets up a conflict between larger growth for successful migration and faster growth for timely eclosion and migration. Goehring and Oberhauser’s (2002) findings in eastern North American monarchs align with ours, while Freedman (2018) showed that resident monarchs from Australia exhibit a pattern consistent with the age–size trade-off. This supports the interpretation that the constraints imposed specifically by long-distance migration in North America have influenced the developmental relationship between age and size in migratory monarchs.

### Larval growth rate is a target of adaptation

Monarchs overcome the age-size tradeoff by modulating stage-specific larval growth rate. In holometabolous insects, adaptive alteration of development time is achieved by either shifting larval growth rate, the body size threshold required to initiate metamorphosis, or a combination of both (Gotthard, 2008; Nylin et al., 1989, 1996). As monarch adult mass did not differ significantly between environments, our data do not support a shifting metamorphosis threshold model. In both environments tested here, monarchs progressed through early larval development more rapidly than queens, and this disparity was greater in fall conditions (Figure 3A). This means that monarchs spend a greater portion of their larval period in the later instars than do queens. Lepidopteran larvae consume approximately 70-90% of their total food intake within their final instar (Assunção-Albuquerque et al., 2010; Dalal & Arora, 2016; Rayalu & Kirankumar, 2024; Waldbauer, 1968). Thus, monarchs, in effect, have evolved a larval growth strategy that enables greater milkweed ingestion by shifting the allocation of a fixed larval growth period from low-consumption early stages to high-consumption later stages. This effect is present in both seasonal conditions, indicating that it is characteristic of the species generally, but the effect is more pronounced in fall conditions.

### Implications for interspecific competition

Where their ranges overlap, monarchs and queens exhibit a distributional pattern consistent with temporal niche partitioning (Brower, 1962). Our data indicate monarchs exhibit faster larval growth, attain larger body sizes, and produce more mature oocytes than queens when reared in common conditions, which should allow monarchs to better exploit shared host-plant resources. Consistent with this expectation, adult monarchs dominate milkweed stands when both species are present (Brower, 1961b, 1962). Why, then, do monarchs vacate the southern breeding ranges if they are expected to outcompete queens?

One hypothesis is that monarchs suffer a cost of rapid larval growth and large body size specifically in these overlapping areas of their southern range. Rapid growth is associated with reduced starvation resistance (Stockhoff, 1991) and increased food requirements (Schroeder, 1976). Schroeder (1976) argued that monarchs may have evolved rapid growth at low metabolic efficiency as a result of low food limitation throughout their evolutionary history. Brower (Brower, 1961b) suggested that larval food sources may be a limiting factor specifically in the southern breeding range where broad-leaved *Asclepias* species (e.g., *A. syriaca*, *A. speciosa*) are less abundant and queen competition occurs. In food-limited conditions, monarchs pupate and eclose at smaller body sizes and experience prolonged larval development times (Johnson et al., 2014; McKay et al., 2016), which could reduce migration success. Seeking high quality, high abundance milkweed in the northern part of their breeding range may alleviate this pressure.

## Conclusion

Migratory insects are at particular risk for phenological mismatches due to changing climate (Sparks et al., 2005; Tarka et al., 2015; Visser & Holleman, 2001). Understanding how migratory life histories shape the evolution of developmental timing traits may be critical for predicting how migratory insects will respond to ongoing shifts in seasonal conditions under climate change or global change more broadly. Our study highlights how these divergent life histories can shape developmental plasticity differently. Monarchs are predicted to experience shifts in their breeding ranges in North America as climate change alters the distributions of their milkweed host plants, with several milkweed species projected to expand northward (Lemoine, 2015). This shift in breeding latitude could have important consequences for seasonal time stress on monarch development due to the earlier onset of cold temperatures, as well as the increase in migration distance to the overwintering sites in central Mexico, which is already proposed to be a contributor to monarch migration decline (e.g., (Davis et al., 2024)).

## Acknowledgements

We acknowledge the support of the Lady Bird Johnson Wildflower Center in Austin, Texas for allowing us to collect queen butterflies on-site in May of 2025. We specifically give thanks to Sean Griffin and Alex Ciongoli for their support during the planning and execution of this collection trip. We thank members of the Green D.E.I. lab for helpful feedback during manuscript preparation. GH was supported by NIH training program T32GM149391 (Michigan Predoctoral Training in Genetics). Butterflies were collected under APHIS permit 526-24-319-33168. Permissions were sought and granted in cases where butterflies were collected on private lands.

## Conflict of Interest Statement

The authors declare no competing interests.

## Author Contributions

G.H. and D.A.G. conceived the ideas and designed methodology; G.H. collected the data; G.H. led data analysis with assistance from D.A.G.; G.H. wrote the initial version of the manuscript; G.H. and D.A.G. contributed critically to the drafts and gave final approval for publication.

## Data Availability Statement

Data are available from the Dryad Digital Repository: https://doi.org/10.5061/dryad.76hdr7tcf

## Notes

### Competing Interest Statement

The authors have declared no competing interest.

## References

Altizer, S., & Davis, A. K. (2010). POPULATIONS OF MONARCH BUTTERFLIES WITH DIFFERENT MIGRATORY BEHAVIORS SHOW DIVERGENCE IN WING MORPHOLOGY. Evolution, 64(4), 1018–1028. 10.1111/j.1558-5646.2010.00946.x

Assunção-Albuquerque, MJT., Peso-Aguiar, MC., & Albuquerque, FS. (2010). Using energy budget data to assess the most damaging life-stage of an agricultural pest Mocis latipes (Guenèe, 1982) (Lepidoptera - Noctuidae). Brazilian Journal of Biology, 70(3), 459–463. 10.1590/s1519-69842010000300001

Bates, D., Mächler, M., Bolker, B., & Walker, S. (2015). Fitting Linear Mixed-Effects Models Using lme4. Journal of Statistical Software, 67(1). 10.18637/jss.v067.i01

Beldade, P., Mateus, A. R. A., & Keller, R. A. (2011). Evolution and molecular mechanisms of adaptive developmental plasticity. Molecular Ecology, 20(7), 1347–1363. 10.1111/j.1365-294x.2011.05016.x

Berner, D., & Blackenhorn, W. U. (2006). Grasshopper ontogeny in relation to time constraints: adaptive divergence and stasis. Journal of Animal Ecology, 75(1), 130–139. 10.1111/j.1365-2656.2005.01028.x

Bradshaw, W. E., & Holzapfel, C. M. (2017). Natural Variation and Genetics of Photoperiodism in Wyeomyia smithii. Advances in Genetics, 99(Evolution622008), 39–71. 10.1016/bs.adgen.2017.09.002

Braendle, C., Davis, G. K., Brisson, J. A., & Stern, D. L. (2006). Wing dimorphism in aphids. Heredity, 97(3), 192–199. 10.1038/sj.hdy.6800863

Brower, L. P. (1961a). Experimental Analyses of Egg Cannibalism in the Monarch and Queen Butterflies, Danaus plexippus and D. gilippus berenice. Physiological Zoology, 34(4), 287–296. 10.1086/physzool.34.4.30161207

Brower, L. P. (1961b). Studies on the Migration of the Monarch Butterfly I. Breeding Populations of Danaus Plexippus and D. Gilippus Berenice in South Central Florida. Ecology, 42(1), 76–83. 10.2307/1933269

Brower, L. P. (1962). Evidence for Interspecific Competition in Natural Populations of the Monarch and Queen Butterflies, Danaus Plexippus and D. Gilippus Berenice in South Central Florida. Ecology, 43(3), 549–552. 10.2307/1933390

Brower, L. P. (1995). Understanding and Misunderstanding the Migration of the Monarch Butterfly (Nymphalidae) in North America: 1857-1995. *Journal of the Lepidopterists’* Society, 49(4), 304–385.

Cayton, H. L., Haddad, N. M., Gross, K., Diamond, S. E., & Ries, L. (2015). Do growing degree days predict phenology across butterfly species? Ecology, 96(6), 1473–1479. 10.1890/15-0131.1

Chaplin, S. B., & Chaplin, S. J. (1981). Comparative Growth Energetics of a Migratory and Nonmigratory Insect: The Milkweed Bugs. The Journal of Animal Ecology, 50(2), 407. 10.2307/4063

Dalal, P. K., & Arora, R. (2016). Impact of temperature on food consumption and nutritional indices of tomato fruit borer, Helicoverpa armigera (Hübner) (Noctuidae: Lepidoptera). Journal of Agrometeorology, 18(1), 62–67. 10.54386/jam.v18i1.901

Davis, A. K., Croy, J. R., & Snyder, W. E. (2024). Dramatic recent declines in the size of monarch butterfly (Danaus plexippus) roosts during fall migration. Proceedings of the National Academy of Sciences, 121(43), e2410410121. 10.1073/pnas.2410410121

Degut, A., Fischer, K., Quque, M., Criscuolo, F., Michalik, P., & Beaulieu, M. (2022). Irreversible impact of early thermal conditions: an integrative study of developmental plasticity linked to mobility in a butterfly species. Journal of Experimental Biology, 225(3). 10.1242/jeb.243724

Denlinger, D. (2022). Insect Diapause. Cambridge University Press.

Dingle, H. (2014). Seasonal migration patterns. In H. Dingle (Ed.), Migration: The Biology of Life on the Move (2nd ed) (pp. 163–182). Oxford University Press.

Dongmo, M. A. K., Bonebrake, T. C., Hanna, R., & Fomena, A. (2018). Seasonal Polyphenism in Bicyclus dorothea (Lepidoptera: Nymphalidae) Across Different Habitats in Cameroon. Environmental Entomology, 47(6), 1601–1608. 10.1093/ee/nvy135

Dussourd, D. E., Harvis, C. A., Meinwald, J., & Eisner, T. (1989). Paternal allocation of sequestered plant pyrrolizidine alkaloid to eggs in the danaine butterfly, Danaus gilippus. Experientia, 45(9), 896–898. 10.1007/bf01954068

Einem, G. E. (2003). Fall migration of Queens, Danaus gilippus strigosus Bates, in Mexico and Texas. *News of the Lepidopterists’* Society, 39–47.

Flockhart, D. T. T., Fitz-gerald, B., Brower, L. P., Derbyshire, R., Altizer, S., Hobson, K. A., Wassenaar, L. I., & Norris, D. R. (2017). Migration distance as a selective episode for wing morphology in a migratory insect. Movement Ecology, 5(1), 7. 10.1186/s40462-017-0098-9

Flockhart, D. T. T., Wassenaar, L. I., Martin, T. G., Hobson, K. A., Wunder, M. B., & Norris, D. R. (2013). Tracking multi-generational colonization of the breeding grounds by monarch butterflies in eastern North America. Proceedings. Biological Sciences / The Royal Society, 280(1768), 20131087–20131087. 10.1098/rspb.2013.1087

Forrest, J., & Miller-Rushing, A. J. (2010). Toward a synthetic understanding of the role of phenology in ecology and evolution. Philosophical Transactions of the Royal Society B: Biological Sciences, 365(1555), 3101–3112. 10.1098/rstb.2010.0145

Fox, J., & Weisberg, S. (2019). An R Companion to Applied Regression. https://www.john-fox.ca/Companion/

Freedman, M. G., Dingle, H., Tabuloc, C. A., Chiu, J. C., Yang, L. H., & Zalucki, M. P. (2017). Non-migratory monarch butterflies, Danaus plexippus (L.), retain developmental plasticity and a navigational mechanism associated with migration. Biological Journal of the Linnean Society, 123(2), 265–278. 10.1093/biolinnean/blx148

Freedman, M. G., Jason, C., Ramírez, S. R., & Strauss, S. Y. (2020). Host plant adaptation during contemporary range expansion in the monarch butterfly. Evolution, 74(2), 377–391. 10.1111/evo.13914

GBIF.org. (2026). Occurrence Download. The Global Biodiversity Information Facility. https://www.gbif.org/occurrence/download/0008544-261023074918325

Goehring, L., & Oberhauser, K. S. (2002). Effects of photoperiod, temperature, and host plant age on induction of reproductive diapause and development time in Danaus plexippus. Ecological Entomology, 27(6), 674–685. 10.1046/j.1365-2311.2002.00454.x

Gotthard, K. (2004). Growth Strategies and Optimal Body Size in Temperate Pararginii Butterflies1. Integrative and Comparative Biology, 44(6), 471–479. 10.1093/icb/44.6.471

Gotthard, K. (2008). Adaptive Growth Decisions in Butterflies. BioScience, 58(3), 222–230. 10.1641/b580308

Gotthard, K., Berger, D., & Rohner, P. (2026). Life-History Evolution of Insects in Response to Climate Variation: Seasonal Timing Versus Thermal Physiology. Annual Review of Entomology, 71(1), 129–148. 10.1146/annurev-ento-121423-013506

Hobson, K. A., Kusack, J. W., & Mora-Alvarez, B. X. (2021). Origins of Six Species of Butterflies Migrating through Northeastern Mexico: New Insights from Stable Isotope (δ2H) Analyses and a Call for Documenting Butterfly Migrations. Diversity, 13(3), 102. 10.3390/d13030102

Johansson, F., Watts, P. C., Sniegula, S., & Berger, D. (2021). Natural selection mediated by seasonal time constraints increases the alignment between evolvability and developmental plasticity. Evolution, 75(2), 464–475. 10.1111/evo.14147

Johnson, H., Solensky, M. J., Satterfield, D. A., & Davis, A. K. (2014). Does Skipping a Meal Matter to a Butterfly’s Appearance? Effects of Larval Food Stress on Wing Morphology and Color in Monarch Butterflies. PLoS ONE, 9(4), e93492. 10.1371/journal.pone.0093492

Kemp, D. J. (2000). The basis of life-history plasticity in the tropical butterfly Hypolimnas bolina (L.) (Lepidoptera: Nymphalidae). Australian Journal of Zoology, 48(1), 67–78. 10.1071/zo99062

Kuda, K. O. and K. (2008). A Field Guide to Monarch Caterpillars (Danaus plexippus). 1–16.

Landau, W. (2021). The targets R package: a dynamic Make-like function-oriented pipeline toolkit for reproducibility and high-performance computing. Journal of Open Source Software, 6(57), 2959. 10.21105/joss.02959

Larsen, K. J., & Lee, R. E. (1994). Cold tolerance including rapid cold-hardening and inoculative freezing of fall migrant monarch butterflies in Ohio. Journal of Insect Physiology, 40(10), 859–864. 10.1016/0022-1910(94)90019-1

Lemoine, N. P. (2015). Climate Change May Alter Breeding Ground Distributions of Eastern Migratory Monarchs (Danaus plexippus) via Range Expansion of Asclepias Host Plants. PLoS ONE, 10(2), e0118614. 10.1371/journal.pone.0118614

Lenth, R. V., & Piaskowski, J. (2026). emmeans: Estimated Marginal Means, aka Least-Squares Means. https://rvlenth.github.io/emmeans/

Lindestad, O., Haugen, I. M. A., & Gotthard, K. (2021). Watching the days go by: Asymmetric regulation of caterpillar development by changes in photoperiod. Ecology and Evolution, 11(10), 5402–5412. 10.1002/ece3.7433

Masaki, S. (1978). Evolution of Insect Migration and Diapause. Proceedings in Life Sciences, 72–100. 10.1007/978-1-4615-6941-1_4

Mateus, A. R. A., Marques-Pita, M., Oostra, V., Lafuente, E., Brakefield, P. M., Zwaan, B. J., & Beldade, P. (2014). Adaptive developmental plasticity: Compartmentalized responses to environmental cues and to corresponding internal signals provide phenotypic flexibility. BMC Biology, 12(1), 97. 10.1186/s12915-014-0097-x

McGillycuddy, M., Popovic, G., Bolker, B. M., & Warton, D. I. (2025). Parsimoniously Fitting Large Multivariate Random Effects in glmmTMB. Journal of Statistical Software, 112(1), 1–19. 10.18637/jss.v112.i01

McKay, A. F., Ezenwa, V. O., & Altizer, S. (2016). Consequences of Food Restriction for Immune Defense, Parasite Infection, and Fitness in Monarch Butterflies. Physiological and Biochemical Zoology, 89(5), 389–401. 10.1086/687989

Meiri, S., & Yom-Tov, Y. (2004). Ontogeny of Large Birds: Migrants do it Faster. The Condor, 106(3), 540–548. 10.1093/condor/106.3.540

Miller-Rushing, A. J., Høye, T. T., Inouye, D. W., & Post, E. (2010). The effects of phenological mismatches on demography. Philosophical Transactions of the Royal Society B: Biological Sciences, 365(1555), 3177–3186. 10.1098/rstb.2010.0148

Müller-Theissen, M. L., Gottdenker, N. L., & Altizer, S. M. (2025). Resistance and Tolerance to Imperfectly Specialized Parasites: Milkweed Butterflies and Their Protozoan Parasites. Ecology and Evolution, 15(3), e70979. 10.1002/ece3.70979

Neupane, N., Goswami, R., Harrison, K., Oberhauser, K., Ries, L., & McCormick, C. (2024). Artificial intelligence correctly classifies developmental stages of monarch caterpillars enabling better conservation through the use of community science photographs. Scientific Reports, 14(1), 27039. 10.1038/s41598-024-78509-w

Nylin, S., Gotthard, K., & Wiklund, C. (1996). Reaction Norms for Age and Size at Maturity in Lasiommata Butterflies: Predictions and Tests. Evolution, 50(3), 1351–1358. 10.1111/j.1558-5646.1996.tb02377.x

Nylin, S., Wickman, P., & Wiklund, C. (1989). Seasonal plasticity in growth and development of the speckled wood butterfly, Pararge aegeria (Satyrinae). Biological Journal of the Linnean Society, 38(2), 155–171. 10.1111/j.1095-8312.1989.tb01571.x

Nylin, S., Wickman, P., & Wiklund, C. (1995). Life-cycle regulation and life history plasticity in the speckled wood butterfly: are reaction norms predictable? Biological Journal of the Linnean Society, 55(2), 143–157. 10.1006/bijl.1995.0033

Ogawa, K., & Miura, T. (2014). Aphid polyphenisms: trans-generational developmental regulation through viviparity. Frontiers in Physiology, 5, 1. 10.3389/fphys.2014.00001

Pfeiler, E. (2024). Reassessment of Infraspecific Nomenclature of the Queen, Danaus gilippus (Nymphalidae: Danainae) with Comments on Movement Ecology of North American Populations. *The Journal of the Lepidopterists’* Society, 78(1), 72–80. 10.18473/lepi.78i1.a7

Rayalu, M. B., & Kirankumar, P. (2024). Eco-biology of the blue pansy butterfly, Junonia Orithya L. (Lepidoptera: Rhopalocera: Nymphalidae) from the east coast of Southern India. Acta Entomology and Zoology, 5(2), 95–100. 10.33545/27080013.2024.v5.i2b.159

Roff, D. A., & Fairbairn, D. J. (2007). The evolution and genetics of migration in insects. BioScience. http://bioscience.oxfordjournals.org/content/57/2/155.short

Rowe, L., & Ludwig, D. (1991). Size and Timing of Metamorphosis in Complex Life Cycles: Time Constraints and Variation. Ecology, 72(2), 413–427. 10.2307/2937184

Saul-Gershenz, L., Grodsky, S. M., & Hernandez, R. R. (2020). Ecology of the Western Queen Butterfly Danaus gilippus thersippus (Lepidoptera: Nymphalidae) in the Mojave and Sonoran Deserts. Insects, 11(5), 315. 10.3390/insects11050315

Scheiner, S. M. (1993). Genetics and Evolution of Phenotypic Plasticity. Annual Review of Ecology and Systematics, 24(1), 35–68. 10.1146/annurev.es.24.110193.000343

Schindelin, J., Arganda-Carreras, I., Frise, E., Kaynig, V., Longair, M., Pietzsch, T., Preibisch, S., Rueden, C., Saalfeld, S., Schmid, B., Tinevez, J.-Y., White, D. J., Hartenstein, V., Eliceiri, K., Tomancak, P., & Cardona, A. (2012). Fiji: an open-source platform for biological-image analysis. Nature Methods, 9(7), 676–682. 10.1038/nmeth.2019

Schroeder, L. A. (1976). Energy, Matter and Nitrogen Utilization by the Larvae of the Monarch Butterfly Danaus plexippus. Oikos, 27(2), 259. 10.2307/3543904

Singh, A. P., Mahajan, S., & Mondal, R. (2017). COMPARATIVE STUDY OF TEMPERATURE DEPENDENT DEVELOPMENT OF FINAL INSTARS LARVAE OF DANAUS CHRYSIPPUS AND JUNONIA IPHITA (LEPIDOPTERA: NYMPHALIDAE) AT ROOM TEMPERATURE. FLORA AND FAUNA, 23(2). 10.33451/florafauna.v23i2pp383-390

Snyder, R. J. (1991). Migration and life histories of the threespine stickleback: evidence for adaptive variation in growth rate between populations. Environmental Biology of Fishes, 31(4), 381–388. 10.1007/bf00002363

Solensky, M. J., & Larkin, E. (2003). Temperature-induced Variation in Larval Coloration in Danaus plexippus (Lepidoptera: Nymphalidae). Annals of the Entomological Society of America, 96(3), 211–216. 10.1603/0013-8746(2003)096[0211:tvilci]2.0.co;2

Soriano-Redondo, A., Gutiérrez, J. S., Hodgson, D., & Bearhop, S. (2020). Migrant birds and mammals live faster than residents. Nature Communications, 11(1), 5719. 10.1038/s41467-020-19256-0

Sparks, T. H., Roy, D. B., & Dennis, R. L. H. (2005). The influence of temperature on migration of Lepidoptera into Britain. Global Change Biology, 11(3), 507–514. 10.1111/j.1365-2486.2005.00910.x

Stockhoff, B. A. (1991). Starvation resistance of gypsy moth, Lymantria dispar (L.) (Lepidoptera: Lymantriidae): tradeoffs among growth, body size, and survival. Oecologia, 88(3), 422–429. 10.1007/bf00317588

Tarka, M., Hansson, B., & Hasselquist, D. (2015). Selection and evolutionary potential of spring arrival phenology in males and females of a migratory songbird. Journal of Evolutionary Biology, 28(5), 1024–1038. 10.1111/jeb.12638

Taylor, O. R., Lovett, J. P., Gibo, D. L., Weiser, E. L., Thogmartin, W. E., Semmens, D. J., Diffendorfer, J. E., Pleasants, J. M., Pecoraro, S. D., & Grundel, R. (2019). Is the Timing, Pace, and Success of the Monarch Migration Associated With Sun Angle? Frontiers in Ecology and Evolution, 7, 442. 10.3389/fevo.2019.00442

Visser, M. E., & Holleman, L. J. M. (2001). Warmer springs disrupt the synchrony of oak and winter moth phenology. Proceedings of the Royal Society of London. Series B: Biological Sciences, 268(1464), 289–294. 10.1098/rspb.2000.1363

Waldbauer, G. P. (1968). The Consumption and Utilization of Food by Insects. Advances in Insect Physiology, 5, 229–288. 10.1016/s0065-2806(08)60230-1

Wood, C. C., & Foote, C. J. (1990). Genetic Differences in the Early Development and Growth of Sympatric Sockeye Salmon and Kokanee (Oncorhynchus nerka), and their Hybrids. Canadian Journal of Fisheries and Aquatic Sciences, 47(11), 2250–2260. 10.1139/f90-250

Yang, L. H., Swan, K., Bastin, E., Aguilar, J., Cenzer, M., Codd, A., Gonzalez, N., Hayes, T., Higgins, A., Lor, X., Macharaga, C., McMunn, M., Oto, K., Winarto, N., Wong, D., Yang, T., Afridi, N., Aguilar, S., Allison, A., … Zeng, Y. (2022). Different factors limit early- and late-season windows of opportunity for monarch development. Ecology and Evolution, 12(7), e9039. 10.1002/ece3.9039

York, H. A., & Oberhauser, K. S. (2002). Effects of Duration and Timing of Heat Stress on Monarch Butterfly (Danaus plexippus) (Lepidoptera: Nymphalidae) Development. Journal of the Kansas Entomological Society, 75(4), 290–298.

Zalucki, M. P. (1982). Temperature and Rate of Development in Danaus plexippus L. and D. chrysippus L. (Lepidoptera:Nymphalidae). Australian Journal of Entomology, 21(4), 241–246. 10.1111/j.1440-6055.1982.tb01803.x

Zalucki, M. P., Brower, L. P., & Alonso-M, A. (2001). Detrimental effects of latex and cardiac glycosides on survival and growth of first-instar monarch butterfly larvae Danaus plexippus feeding on the sandhill milkweed Asclepias humistrata. Ecological Entomology, 26(2), 212–224. 10.1046/j.1365-2311.2001.00313.x

Zalucki, M. P., & Kitching, R. L. (1982). The Analysis and Description of Movement in Adult Danaus Plexippus L. (Lepidoptera: Danainae). Behaviour, 80(3–4), 174–197. 10.1163/156853982x00346

Zalucki, M. P., & Malcolm, S. B. (1999). Plant Latex and First-Instar Monarch Larval Growth and Survival on Three North American Milkweed Species. Journal of Chemical Ecology, 25(8), 1827–1842. 10.1023/a:1020929732223

