## Supplement 1 for "Developmental Timing is a Target of Seasonal Adaptation of Migration"

Supplementary Table 1: Development time models summarized

| Phenotype (response) | Model Structure | Model Family | $\chi^2$ (df) | Summary of effect (p-value) |
| --- | --- | --- | --- | --- |
| Larval Development Time | time_to_pupation ~ species * environment + (1 \| family_line) + (1 \| cage_number) | Gaussian | Species: 3.2057 (1)<br>Environment: 661.2359 (1)<br>Species x Env: 6.8137 (1) | Species: 0.73382<br>**Environment: < 2.2e-16**<br>**Species x Env: 0.009046** |
| Pupal Development Time | time_to_eclosion ~ species * environment + (1 \| family_line) + (1 \| cage_number) | Gaussian | Species: 18.585 (1)<br>Environment: 1483.22 (1)<br>Species x Env: 12.799 (1) | **Species: 1.625e-05**<br>**Environment: < 2.2e-16**<br>**Species x Env: 0.0003468** |
| Total Development Time | total_devo ~ species * environment + (1 \| family_line) + (1 \| cage_number) | Gaussian | Species: 6.6773 (1)<br>Environment: 2230.9658 (1)<br>Species x Env: 20.0855 (1) | **Species: 0.009765**<br>**Environment: < 2.2e-16**<br>**Species x Env: 7.406e-06** |

Supplementary Table 2: Larval traits models summarized

| Phenotype (response) | Model Structure | Model Family | $\chi^2$ (df) | Summary of effect (p-value) |
| --- | --- | --- | --- | --- |
| Larval Mass (day 8)(Fall) | log(fall_larval_mass) ~ species * instar + (1 \| family) + (1 \| cage_ID) | Gaussian (log response) | Species: 1.5040 (1)<br>Instar: 33.8972 (1)<br>Species x Instar: 1.1101 (1) | Species: 0.2201<br>**Instar: 5.81e-09**<br>Species x Instar: 0.2921 |
| Head Capsule Diameter (day 8)(Fall) | log(fall_head_capsule) ~ species * instar + (1 \| family) + (1 \| cage_ID) | Gaussian (log response) | Species: 0.8518 (1)<br>Instar: 1163.6775 | Species: 0.35603<br>**Instar: < 2e-16** |

| | | | | |
|---|---|---|---|---|
| | | | (1)<br>Species x Instar: 3.8252<br>(1) | Species x Instar: 0.05049 |
| Larval Mass (day 8)(Summer) | summer_larval_mass ~ species * instar + (1 \| family) + (1 \| cage_ID) | Gamma (log) | Species: 0.5381<br>(1)<br>Instar: 16.5828<br>(1)<br>Species x Instar: 3.0698<br>(1) | Species: 0.46324<br>**Instar: 4.657e-05**<br>Species x Instar: 0.07976 |
| Head Capsule Diameter (day 8)(Summer) | log(summer_head_capsule) ~ species * instar + (1 \| family) + (1 \| cage_ID) | Gaussian (log response) | Species: 0.0223<br>(1)<br>Instar: 580.8862<br>(1)<br>Species x Instar: 17.6465<br>(1) | Species: 0.8814<br>**Instar: < 2.2e-16**<br>**Species x Instar: 2.66e-05** |
| Instar 4 Mass (day 8) | log(instar4_mass) ~ species * environment + (1 \| family) + (1 \| cage_ID) | Gaussian (log response) | Species: 1.0855<br>(1)<br>Environment: 0.3648<br>(1)<br>Species x Env: 3.4318<br>(1) | Species: 0.29746<br>Environment: 0.54587<br>Species x Env: 0.06395 |
| Instar 4 Head Capsule Diameter (day 8) | log(instar4_headcapsule) ~ species * environment + (1 \| family) + (1 \| cage_ID) | Gaussian (log response) | Species: 5.2466<br>(1)<br>Environment: 0.0133<br>(1)<br>Species x Env: 4.1130<br>(1) | **Species: 0.02199**<br>Environment: 0.90822<br>**Species x Env: 0.04255** |

Supplementary Table 3: Adult traits models summarized

| **Phenotype (response)** | **Model Structure** | **Model Family** | **$\chi^2$ (df)** | **Summary of effect (p-value)** |
|---|---|---|---|---|
| Adult Mass | `log(adult_mass) ~ species * environment + sex + (1 \| family_line) + (1 \| cage_number)` | Gaussian (log response) | Species: 34.4242 (1)<br>Environment: 6.5959 (1)<br>Sex: 36.4480 (1)<br>Species x Env: 5.9229 (1) | **Species: 4.432e-09**<br>**Environment: 0.01022**<br>**Sex: 1.568e-09**<br>**Species x Env: 0.01495** |
| Forewing Length | `forewing_length ~ species * environment + sex + (1 \| family_line) + (1 \| cage_number)` | Gaussian | Species: 133.1585 (1)<br>Environment: 4.7407 (1)<br>Sex: 3.5262 (1)<br>Species x Env: 0.4876 (1) | **Species: < 2e-16**<br>**Environment: 0.02946**<br>Sex: 0.06041<br>Species x Env: 0.48499 |
| Mature Oocyte Count (females only) | `oocyte_count ~ species * environment + (1 \| family_line) + (1 \| cage_number), ziformula = ~1` | Negative Binomial (Zero Inflation) | Species: 18.9210 (1)<br>Environment: 0.2240 (1)<br>Species x Env: 0.4472 (1) | **Species: 1.362e-05**<br>Environment: 0.6360<br>Species x Env: 0.5037 |

***Bolded terms in the effects summarized column indicated significant fixed effects or interactions***
